# Characterization of Resveratrol and 4,4′-Dihydroxy-trans-stilbene Metabolites via UHPLC/ESI-QTOF-MS and Their Anti-Invasive Activity in HepG2 and HUH7 Hepatocarcinoma Lines

**DOI:** 10.64898/2026.12.10.772821

**Authors:** Giuseppe Gravano, Mattia De Vita, Barbara Mannucci, Ilaria Maffini, Lucia Anna Stivala, Monica Savio

## Abstract

The therapeutic translation of Resveratrol (RSV) is highly constrained by its poor bioavailability, driven by rapid hepatic Phase II conjugation (sulphation and glucuronidation). This study investigates 4,4’-dihydroxy-trans-stilbene (DHS), a structurally symmetric RSV analogue characterized by superior chemical stability and *in vitro* biological properties. We systematically mapped the early metabolic steps and antitumoral efficacy of DHS compared to RSV in two human hepatocarcinoma (HCC) cell lines, HepG2 and HUH7. While intracellular and extracellular metabolic fates were characterized using Ultra-High-Performance Liquid Chromatography coupled with Electrospray Ionization Quadrupole Time-of-Flight High-Resolution Mass Spectrometry (UHPLC-ESI-qTOF-MS), cellular migration was evaluated via Wound healing and Boyden chamber assays. Metabolic profiling revealed distinct cell line-specific biotransformation pathways. In HepG2 cells, RSV was rapidly and almost quite totally converted into sulphate and glucuronide conjugates, whereas DHS exhibited a lower clearance rate, with glucuronidation being the predominant pathway. In contrast, RSV remained largely unmetabolized in HUH7cell pellets, though DHS metabolic derivatives were efficiently exported into the extracellular medium, primarily as DHS-sulphate. DHS demonstrated significantly higher potency in inhibiting cell migration compared to RSV, particularly at 48 and 72 hours. These findings demonstrate that DHS possesses enhanced metabolic stability and superior anti-migratory activity over RSV, highlighting its potential as a promising candidate for targeted HCC therapy.

## 1. Introduction

Hepatocellular carcinoma (HCC) remains one of the most aggressive malignancies worldwide, characterized by poor prognosis and limited therapeutic options due to its high metastatic potential and chemoresistance [1]. In recent decades, natural dietary polyphenols have attracted considerable interest as potential chemopreventive and chemotherapeutic agents [2]. Among these, the stilbene Resveratrol (RSV; 3,5,4’-trihydroxy-trans-stilbene) has been extensively documented for its multi-targeted antioxidant, antiproliferative and anti-inflammatory properties [3–6]. RSV exerts its biological actions primarily through the modulation of signaling pathways governing cell proliferation, apoptosis, and cell motility. In particular, the hydroxyl (−OH) groups on the stilbene scaffold, specifically the 4’-OH position, play a pivotal role in mediating these interactions [7]. Despite promising *in vitro* evidence, the clinical translation of RSV is severely hindered by its remarkably poor systemic bioavailability [8–10]. Following oral administration, RSV undergoes rapid and extensive first-pass hepatic metabolism [11–12]. It is efficiently recognized by Phase II drug-metabolizing enzymes, leading to rapid conversion into highly polar sulphate and glucuronide conjugates. While various formulation strategies, such as nanoencapsulation or combinations with metabolic bioenhancers, have been explored to increase the plasma concentration of the parent compound, achieving the micromolar thresholds required to exert robust antitumoral effects *in vivo* remains an unresolved challenge.

To overcome these pharmacokinetic limitations, structural analogues of RSV have been synthesized. Among these, 4,4’-dihydroxy-trans-stilbene (DHS) represents a highly promising derivative. Structurally characterized by a symmetric arrangement containing two hydroxyl groups located at the 4 and 4’ positions, DHS was initially generated synthetically and subsequently identified as a natural constituent of *Yucca periculosa* [13]. Preliminary chemical characterizations indicate that DHS possesses superior intrinsic stability and enhanced antioxidant and anti-proliferative capabilities *in vitro* compared to RSV [14–15].

However, despite its promising biological profile, comprehensive data regarding the metabolic fate of DHS in human hepatic models has been lacking. Given its structural kinship with RSV, it is crucial to determine whether DHS undergoes identical metabolic clearance, which could limit its translational value. Mapping these early metabolic steps in human hepatocytes is essential to establish whether DHS is rapidly converted into polar conjugates that might increase, diminish or abolish its biological efficacy; whether these conjugation products accumulate inside the cells or are efficiently cleared via active efflux transport.

Therefore, the aim of this project was to systematically characterize the DHS hepatic metabolic profile investigating Phase II biotransformation (sulphation and glucuronidation) in both the intracellular fraction (cell pellet) and extracellular medium (supernatant) of two distinct human hepatocarcinoma cell lines, HepG2 and HUH7, utilizing Ultra-High-Performance Liquid Chromatography coupled to High-Resolution Mass Spectrometry (UHPLC/MS-qTOF). In addition, the antimigratory properties of the RSV analogue in both hepatocarcinoma cell lines were studied, using Wound healing and Boyden chamber assays.

## 2. Materials and Methods

### 2.1 Reagents, Cell culture and treatment

Resveratrol (RSV) and 4,4’-dihydroxy-trans-stilbene (DHS) were purchased from Santa Cruz Biotechnology, dissolved in DMSO and used at the final concentration of 30 µM for 24 hours of treatment.

Two established human hepatocarcinoma cell lines, HepG2 and HUH7, were utilized as *in vitro* experimental models. The HepG2 cell line (ATCC HB-8065) exhibits an epithelial-like morphology and was originally isolated from the hepatocellular carcinoma tissue of a 15-year-old Caucasian male. The HUH7 cell line (kindly provided by Prof. A. Ferrigno) similarly displays epithelial-like features but originates from a 57-year-old Japanese male. Both cell lines were maintained under sterile conditions in a humidified incubator at 37°C under a 5% CO_2_ atmosphere. The complete growth medium was formulated as follows:

- High-glucose Dulbecco’s Modified Eagle Medium (DMEM; Sigma-Aldrich);
- 10% (v/v) Heat-inactivated Foetal Bovine Serum (FBS; Gibco-Invitrogen);
- 1% (v/v) L-Glutamine;
- 1% (v/v) Penicillin-Streptomycin solution (final concentration: 100 IU/mL penicillin, 100 μg/mL streptomycin).

### 2.2 Biochemical Analysis and Metabolite Extraction

To assess cellular internalization, intracellular accumulation, and metabolic transformation, HepG2 and HUH7 cells were seeded to achieve approximately 20×10^6^ cells per sample and incubated for 24 hours under standard conditions with either 30 µM RSV, 30 µM DHS, or growth medium alone (untreated negative control). Following incubation, cell culture supernatants and cell pellets were collected separately and stored at −20 °C and −80 °C, respectively.

#### 2.2.1 Supernatant Extraction

Extracellular fractions were processed on ice to prevent metabolite degradation. A 150 µL aliquot of cell culture supernatant was mixed with an equal volume (150 µL) of cold extraction solvent (methanol acidified with 1% v/v formic acid) to promote protein precipitation. The mixture was incubated on ice for 5–10 minutes and then centrifuged at 12,000 rpm for 5 minutes at room temperature. The clarified supernatant was transferred to glass vials pre-rinsed with pure methanol.

#### 2.2.2 Pellet Extraction

Cell pellets were subjected to chemical lysis and mechanical disruption. The pellets were washed twice with ice-cold PBS to clear residual extracellular components. Acidified methanol (1% v/v formic acid) was added to the dry pellets at a 3:1 solvent-to-pellet volumetric ratio (typically 300 µL). Samples were vigorously resuspended and centrifuged at 15,000 rpm for 25 minutes at 4 °C. The clarified supernatant was transferred to pre-rinsed glass vials, concentrated to dryness under a gentle nitrogen stream, and reconstituted in a 50:50 (v/v) water/methanol mixture for chromatographic analysis.

### 2.3 UHPLC-ESI-qTOF-MS Analysis

Targeted metabolomic analysis was performed utilizing an ExionLC Ultra-High-Performance Liquid Chromatography system coupled to a X500B QTOF high-resolution mass spectrometer (SCIEX) equipped with a Twin Sprayer Electrospray Ionization (ESI) probe controlled by SCIEX OS software (v. 3.0.0).

Chromatographic separation was achieved at 25 °C using a Kinetex EVO C18 column (100 mm length × 2.1 mm diameter, 2.6 µm particle size; Phenomenex). The mobile phase consisted of water containing 0.1% v/v formic acid (A) and acetonitrile containing 0.1% v/v formic acid (B) eluted at a flow rate of 0.2 mL/min. The optimized gradient profile was programmed as follows: 0.0–0.1 min, 5% B; 0.1–4.0 min, 5–40% B; 4.0–15.0 min, 40–50% B; 15.0–20.0 min, 50–80% B; 20.0–25.0 min, 80% B; 25.0–25.1 min, 80–5% B; 25.1–40.0 min, 5% B. The injection volume was 5 µL. Mass spectra were recorded by using negative electrospray ionization (ESI) in full scan data acquisition mode, under the following operational settings optimized to provide the highest abundance of the [M−H]^−^ ions for all the analytes: curtain gas 35 psi; ion source gas 1 45psi; ion source gas 2 55 psi; source temperature 350 °C; spray voltage −4500 V; declustering potential −80 V; collision energy −10 V. Full scan spectra were acquired across a m/z range of 100–2000 Da. Mass calibration was performed prior to analysis using the ESI Negative Calibration solution for the SCIEX X500 system (SCIEX).

Identification of RSV and DHS in the samples has been achieved by comparison of their mass spectra and retention times with those of the reference standards in methanol recorded at 50 µg/ mL. In the absence of reference standards, the glucuronidated and sulfated metabolites of RSV and DHS (supposed to be both trans-resveratrol-diglucuronide derivatives and trans-resveratrol-glucuronide-sulfate derivatives, designed in ChemDraw) were considered identified when the mass accuracy error of the recorded mass was less than or equal to 5 ppm compared to theoretical values. The blank, represented by pellet and supernatant of untreated HepG2 and HUH7 cells, contained no peaks to interfere with RSV, DHS and their metabolites. All the analytes produced well-defined peaks at retention times of 7.05 min for resveratrol (RSV), 6.18 min for RSV glucuronide (RSVg), 9.72 min for RSV sulfate (RSVs) and 8.37 min for 4,4’-dihydroxy-trans-stilbene (DHS), 7.14 min for DHS glucuronide (DHSg) and 11.72 min for DHS sulfate (DHSs). Data processing was performed by using the SCIEX OS software (v. 3.0.0) for the detection and integration of the peaks of the [M−H]^−^ ions at m/z 227.0713 (RSV), m/z 403.1032 (RSVg), m/z 307.0280 (RSVs), m/z 211.0764 (DHS), m/z 387.1085 (DHSg), m/z 291.0332 (DHSs). Retention times, detection ions and massess for the target compounds are summarized in Table I.

**Table I:** Retention times, detection ions masses for the target compounds.

| **Compound/ Metabolite** | **Retention time (min)** | **Formula** | **Molecular weight (Da)** | **m/z [M-H]<sup>-</sup> (Da) theorical value** |
|---|---|---|---|---|
| **Resveratrol (RSV)** | 7.05 | C<sub>14</sub>H<sub>12</sub>O<sub>3</sub> | 228.0786 | 227.0713 |
| **RSV-Glucuronide** | 6.18 | C<sub>20</sub>H<sub>20</sub>O<sub>9</sub> | 404.1107 | 403.1032 |
| **RSV-Sulphate** | 9.72 | C<sub>14</sub>H<sub>12</sub>O<sub>6</sub>S | 308.0354 | 307.0280 |
| **DHS** | 8.37 | C<sub>14</sub>H<sub>12</sub>O<sub>2</sub> | 212.0837 | 211.0764 |
| **DHS-Glucuronide** | 7.14 | C<sub>20</sub>H<sub>20</sub>O<sub>8</sub> | 388.1158 | 387.1085 |
| **DHS-Sulphate** | 11.72 | C<sub>14</sub>H<sub>12</sub>O<sub>5</sub>S | 292.0405 | 291.0332 |

Levels of RSV and DHS have been estimated by a ‘single point’ calibration method, by comparing the peak areas of the target analytes with the peak areas of the corresponding reference standards at a proper concentration. A semi-quantitative approach was then adopted to estimate the quantity ratios of the metabolites (RSVg, RSVs, DHSg and DHSs) and determine their relative quantities, allowing different samples to be compared with each other to identify differences in the distribution of the derivatives under the experimental conditions tested.

### 2.4 Wound Healing Migration Assay

To evaluate the long-term capacity of RSV and DHS to modulate cell motility, a Wound healing assay was performed over a 72 hour time course. Cells were seeded at a density of 30,000 cells per chamber in 70 µL of complete medium into commercial silicone inserts (Ibidi) placed within standard culture plates. These inserts provide two independent compartments separated by a physical barrier, generating a highly reproducible, cell-free linear gap of exactly 500 µm without inducing mechanical damage to the plastic substrate or the cell monolayer.

Following a 24 hour initial incubation to allow cell adherence and confluent monolayer formation, the silicone inserts were carefully removed using sterile forceps. Monolayers were rinsed with Phosphate-Buffered Saline (PBS) to clear non-adherent dead cells and cellular debris, and fresh medium was added. Baseline images of the cell-free gap were captured with optical magnification using an inverted microscope (Nikon Eclipse Ts2) equipped with a digital camera (Nikon D3300). This time point was designated as Time Zero (0 hour).

Cells were organized in 4 different groups: Control (untreated growth medium); DMSO (vehicle control containing an equivalent volume of dimethyl sulfoxide); RSV and DHS (cells treated with RSV or DHS at a final concentration of 30 μM). Cells were incubated under standard conditions for 24, 48, and 72 hours, with full medium replacement and fresh treatment allocation performed every 24 hours. Phase-contrast images of the wound area were recorded at each designated time interval. Quantitative gap analysis was performed using ImageJ software. To convert pixel measurements into micrometers, a reference image of a graded calibration ruler was acquired under identical optical settings. The migration rate was expressed as the percentage of wound closure relative to the initial gap width at 0 hours.

### 2.5 Boyden Chamber Transwell Migration Assay

The short-term migratory response toward a chemotactic stimulus was examined using a 48-well micro-chemotaxis Boyden chamber system (NeuroProbe).

The filters were immersed in 0.5 M acetic acid (CH_3_COOH) for 24 hours with the glossy surface facing downward. After rinsing with MilliQ water, the filters were transferred into a Type I bovine collagen solution (Twin Helix) (100 µg/mL in 0.1 M CH3COOH) for 48 hours to optimize cell attachment and subsequently air-dried under sterile conditions.

Prior to compound testing, a preliminary assay determined the optimal concentration of FBS required to act as the chemoattractant. Serum-free medium (negative control) and medium supplemented with sequential concentrations of FBS (1.25, 2.5, 5, 10, 15, and 20%) were placed in the lower wells (30 µL per well). The chamber was assembled by placing the collagen-coated filter over the lower compartment (matt side facing upward), followed by the silicone sealing gasket and the upper chamber component.

Confluent HepG2 and HUH7 cultures were trypsinized, collected, and centrifuged at 1,300 rpm for 5 minutes. Pellets were washed twice with serum-free medium and resuspended to a density of 1×10^6^ cells/mL. A 50 µL aliquot of this cell suspension (equivalent to 50,000 cells) was loaded into the upper wells. Following a 4-to-6-hour incubation at 37 °C, the chamber was disassembled for cell processing.

The polycarbonate filter was processed using a Diff-Quick staining kit according to the following protocol:

- Immersion in Diff-Quick Fixative (triarylmethane dye in methanol) for 2 minutes;
- Immersion in Diff-Quick Solution I (xanthene dye buffer) for 2.5 minutes;
- Immersion in Diff-Quick Solution II (thiazine dyes in buffer) for 1.5 minutes;
- Rinsing in MilliQ water to clear excess dye.

Cells remaining on the upper (non-migrated) surface of the filter were mechanically removed using a cotton swab. The filter was mounted on a glass slide with the migrated cells facing downward using dibutyl phthalate xylene (DPX) mounting medium. Migrated cells were quantified across representative fields under an optical microscope at 10 times magnification to establish the optimal chemoattractant concentration, which was determined to be 5% FBS for both cell lines.

To determine the direct anti-migratory effects of RSV and DHS, the molecules were introduced into the lower chambers at a final concentration of 30 µM in medium containing 5% FBS.

Cells prepared in serum-free media were seeded in the upper compartments as described before. After 4 hours of incubation, the filters were fixed, stained, mounted, and analyzed.

### 2.6 Statistical Analysis

Data are expressed as the mean +/− standard deviation (SD) of at least n=3 independent biological replicates. Statistical evaluations were performed by the Student *t*-test. Comparisons between multiple experimental cohorts over time were conducted via One-Way or Two-Way Analysis of Variance (ANOVA), followed by post-hoc Tukey or Sidak multiple comparison tests. Differences were defined as statistically significant at *p<0.05, * *p<0.01, and * * * p<0.001.

## 3. Results

### 3.1 LC/MS Targeted Metabolomic Profiling

Analysis of the reference standards (50 µg/mL) established that parental RSV eluted at a retention time (Rt) of 7.569 minutes, yielding a peak area of 1.01×10^8^ (Fig. 1). Parental DHS eluted at an Rt of 8.239 minutes, with a peak area of 3.64×10^7^ (Fig. 1). Chromatograms from the untreated control cohorts (data not shown) showed no endogenous interfering peaks at these retention times, confirming that all discovered architectural conjugates resulted from cell-mediated biotransformation.

**Fig. 1.**
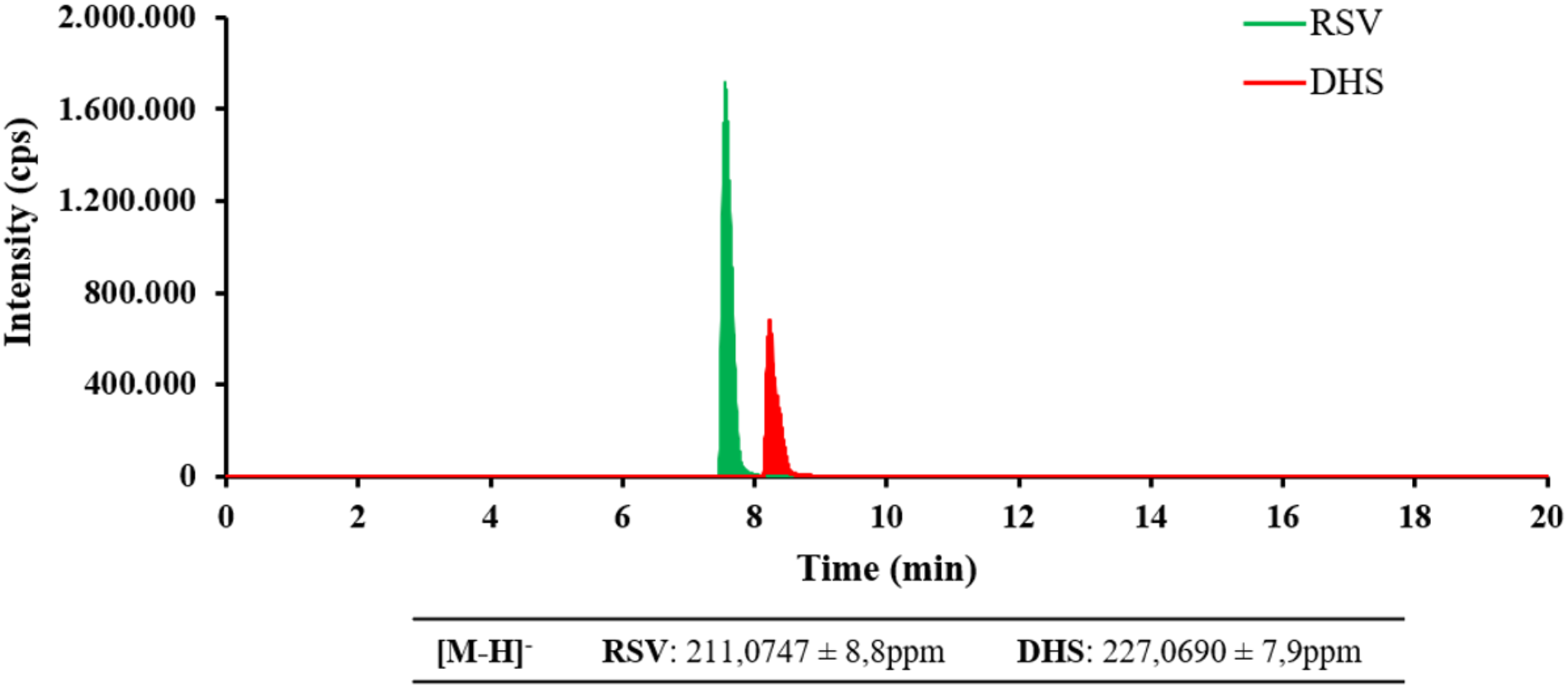
HPLC profiles for RSV and DHS at 50μg/mL used as standards for biochemical analysis.

#### 3.1.1 Characterization of Biotransformation in HepG2 Cells

Extracted ion chromatograms from HepG2 samples revealed substantial differences in metabolic processing between the two stilbene structures.

Following 24 hours of exposure, RSV was detected in the intracellular fraction, with a concentration of 5.08 μg/mL, corresponding to 55.6% relative percentage. This indicates a partially metabolic clearance. The intracellular profile was dominated by two primary Phase II biotransformation products: RSVs ([M−H]^−^ = 307.0282) corresponding to 43.5% and RSVg ([M−H]^−^ = 403.1034) corresponding to 0.9%, with the sulphate conjugate identified as the primary metabolite. Chromatographic analysis of the cell pellet showed a distinctive doublet peak for RSV and DHS, suggesting intracellular isomerization into its *cis* isoform during incubation (Fig. 2A, 2C). In extracellular supernatant RSV showed to a concentration of 4.17 μg/mL with a percentage of 20.5; the doublet peak is also present at the level of extracellular supernatant, similarly the RSVs (75.3%) and RSVg (4.2%) (Fig. 2B).

**Fig. 2.**
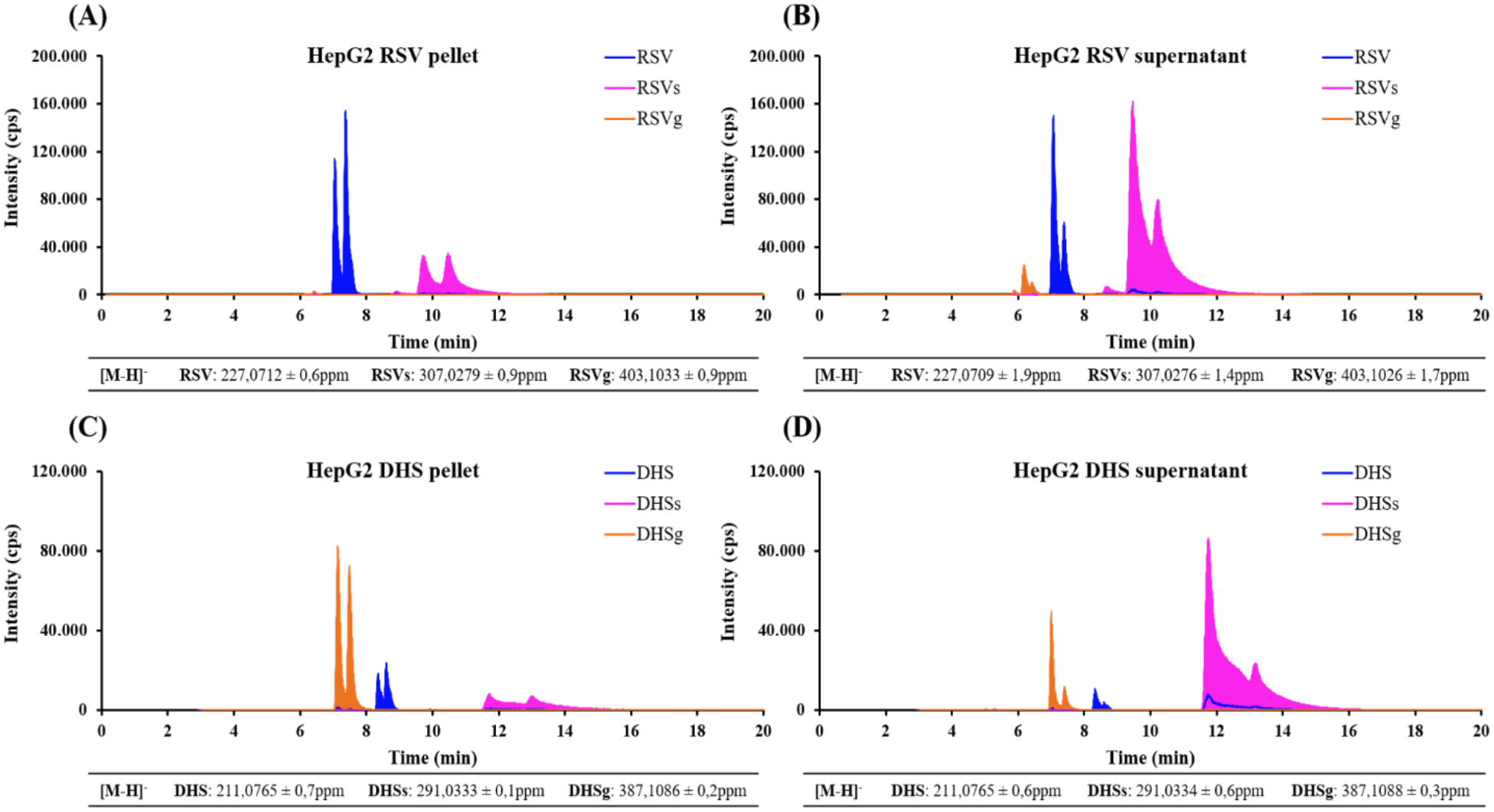
Isolated HPLC peaks of stilbenes and their metabolities on HepG2 cell pellet (A, C) and cell supernatant (B, D) after treatment with 30μM RSV or DHS for 24 hours.

DHS exhibited a different metabolic profile in HepG2 cells (Fig. 2C-D). After 24 hours, a fraction of unmodified DHS remained intact within the intracellular compartment, with a concentration of 2.4 μg/mL, corresponding to 14%. Targeted metabolite tracking confirmed the formation of both DHSg ([M−H]^−^ = 387.1085) and DHSs ([M−H]^−^ = 291.0333) representing 60% and 26%, respectively (2C). Analysis of the extracellular supernatant revealed a small amount of DHS (0.74 μg/mL, 2.4%), along with prominent peaks for both polar conjugates. Peak identities were confirmed by MS (data not shown). Notably, DHS-sulphate was found in much higher concentrations (86.4%) in the supernatant than in the pellet (DHSg 11.15%), indicating active secretion by HepG2 cells; this suggested a partial uptake and more likely an efflux of molecules and its metabolites. Interestingly, DHSs is mostly secreted by cells.

#### 3.1.2 Characterization of Biotransformation in HUH7 Cells

HUH7 cells displayed a distinctly lower metabolic clearance capacity for both analytes compared to HepG2 cells, revealing cell line-specific metabolic pathway. Within the intracellular fraction of HUH7 cells, RSV remained slightly unmetabolized after 24 hours showing a concentration mass of 3.8 μg/mL and a relative percentage of 71. Chromatographic analysis of the cell pellet showed a distinctive doublet peak for RSV and DHS, suggesting intracellular isomerization into its *cis* isoform during incubation (Fig. 3A-C). RSVs and RSVg were detected; they formed a fraction of the total intracellular profile corresponding to 29 and 0.4%, respectively (Fig. 3A). In HUH7 supernatant, RSV was found with a concentration of 0.43 μg/mL (4.3%). Consistent with the HepG2 data, RSVs was the primary metabolic derivative in the extracellular supernatant (93.5%) with the RSVg at 2.2% (Fig. 3B).

**Fig. 3.**
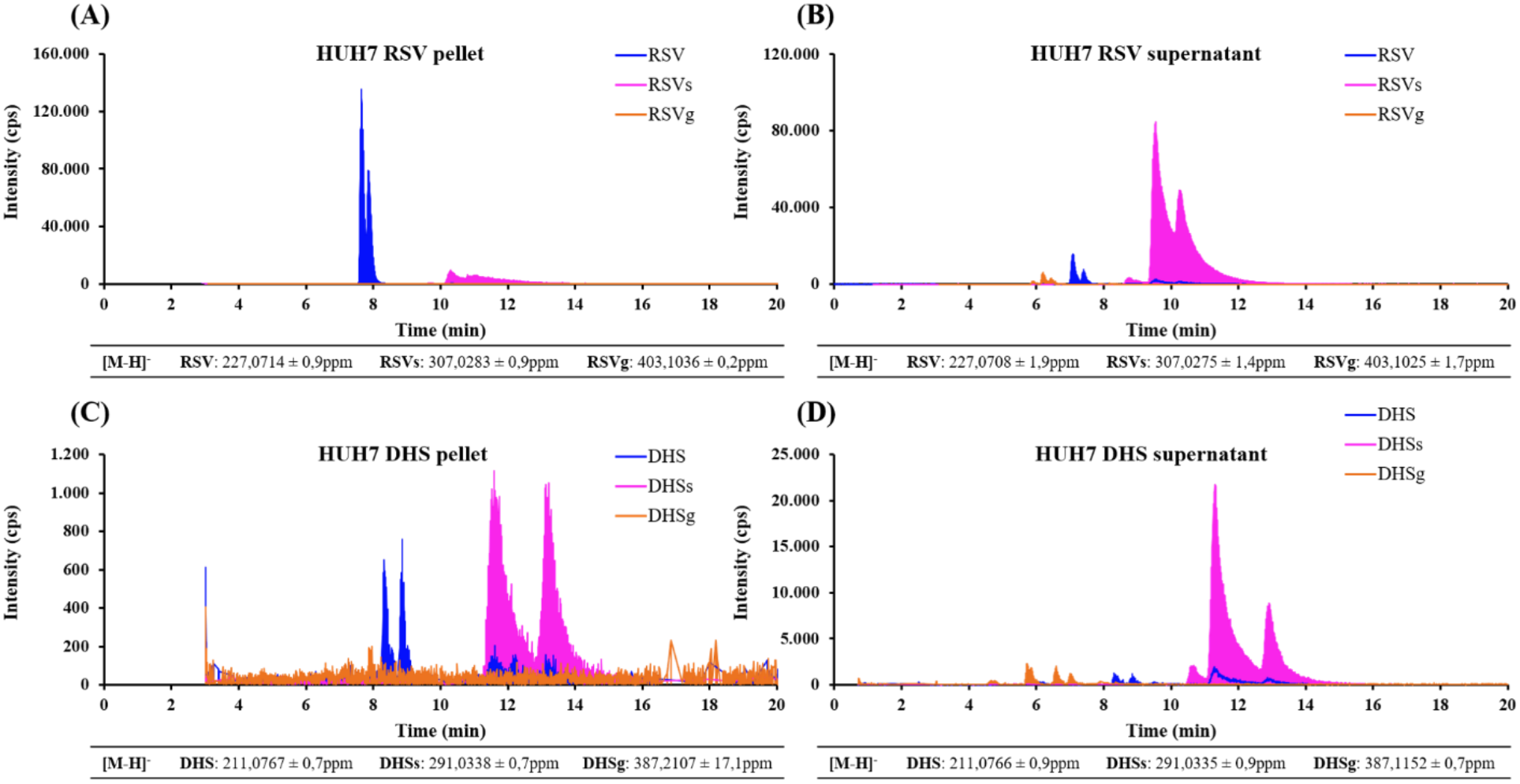
Isolated HPLC peaks of stilbenes and their metabolities on HUH7 cell pellet (A, C) and cell supernatant (B, D) after treatment with 30μM RSV or DHS for 24 hours.

Chromatographic analysis of the HUH7 cell pellet after 24 hours revealed a small peak corresponding to unmodified DHS with a concentration mass of 7.65×10^−2^ μg/mL (15.5%) (Fig. 3C). Corresponding intracellular Phase II conjugates (DHSs or DHSg) could be identified within the pellet matrix with a relative percentage of 83 and 1.7%, respectively (Fig. 3C). Similarly, profiling the extracellular supernatant (Fig. 3D) a large amount of DHSs (96%) was found, and DHSg was detected at 2.44%. This indicates that HUH7 cells rapidly and efficiently export DHS metabolic derivatives into the extracellular environment immediately following intracellular conjugation.

### 3.2 Wound Healing Migration Profiles

#### 3.2.1 Anti-Migratory Kinetics in HepG2 Cells

Quantification of the residual wound area revealed distinct, time-dependent closure rates between treated and untreated conditions in HepG2 cultures. Untreated control cells progressively entered the scratch zone, reducing the open gap to 93.1% ± 1.7 at 24 hours, 78.6% ± 8.4 at 48 hours, and 76.4% ± 6.3 at 72 hours. The DMSO vehicle cohort displayed a parallel migration kinetic (96.0% ± 3.0 at 24 hours, 81.8% ± 6.7 at 48 hours, and 72.7% ± 4.0 at 72 hours), demonstrating that the solvent had no independent biological effect on cell motility. In addition, One-Way ANOVA confirmed that there were no significant statistical variations in initial wound width among the four allocated experimental groups at Time Zero (0 hours) for either the HepG2 or HUH7. Incubation with 30 μM RSV did not induce a significant reduction in HepG2 migration velocity compared to control cells, with gap percentages remaining at 94.3% ± 4.5 at 24 hours, 84.9% ± 2.8 at 48 hours, and 82.9% ± 7.2 at 72 hours. Conversely, 30 μM DHS treatment exerted a more pronounced inhibitory effect on collective cell migration. In DHS-treated wells, the remaining wound gap sizes were 96.8% ± 2.6 at 24 hours, 95.3% ± 1.1 at 48 hours, and 82.9% ± 14.9 at 72 hours. Notably, DHS-induced migration inhibition achieved statistical significance at the 48-hour time point when compared directly against both the untreated control (p < 0.05) and DMSO groups (p < 0.05). Furthermore, a highly significant difference was confirmed between the anti-migratory efficacy of RSV and DHS at 48 hours (p < 0.01), as illustrated in Fig. 4.

**Fig. 4.**
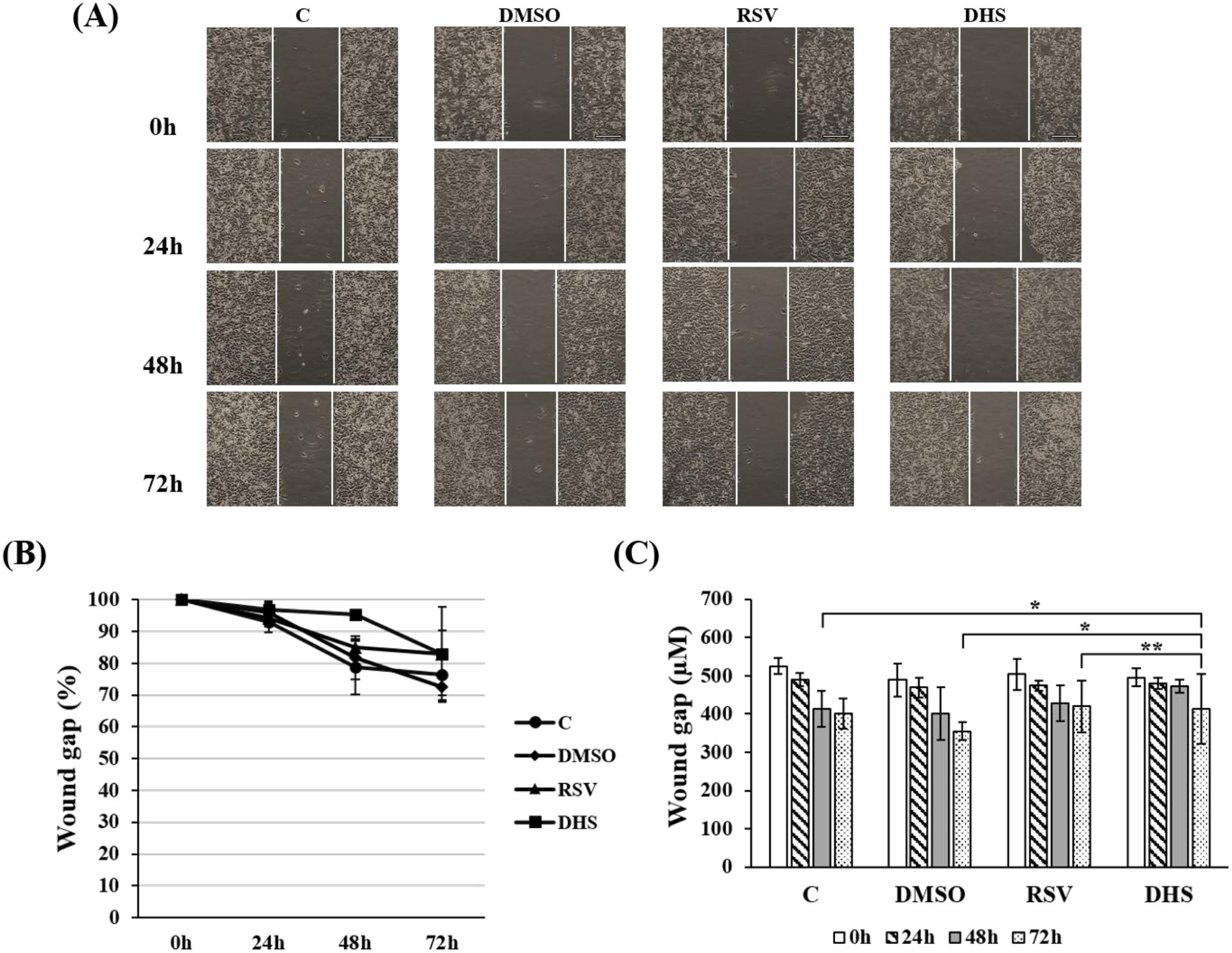
Representative images of Wound healing assay of HepG2 cells after treatment up to 72 hours with 30μM stilbenes and their solvent control (A). Percentage of the gap size over time; 100% corresponds to the wound totally open (B). Length of the wound of the four experimental conditions over time (C). * p< 0.05, ** p<0.01. Scale bar 200µm.

#### 3.2.2 Anti-Migratory Kinetics in HUH7 Cells

HUH7 cell line exhibited higher baseline migratory rates, which emphasized the differences between the treatments. Untreated HUH7 controls rapidly closed the artificial wound, with remaining gap sizes dropping to 44.1% ± 10.3 at 24 hours, 21.4% ± 4.9 at 48 hours, and reaching near-complete closure at 4.4% ± 3.8 by 72 hours. The DMSO control trend was statistically identical to the baseline.

Both stilbene interventions significantly suppressed this migratory behaviour. RSV administration restricted wound closure, maintaining gap widths of 75.6% ± 6.8 at 24 hours, 58.8% ± 8.8 at 48 hours, and 47.1% ± 9.1 at 72 hours (p < 0.5, p < 0.01, and p < 0.01 versus control, respectively). DHS treatment demonstrated an even higher potency in suppressing motility, maintaining the open gap area at 85.7% ± 8.3 at 24 hours, 82.8% ± 10.0 at 48 hours, and 75.8% ± 9.9 at 72 hours. The differences between DHS and the baseline controls (Control and DMSO) were highly significant across all time points (p < 0.001 at 24, 48 and 72 hours). Direct statistical comparisons between the two analogues confirmed that DHS was significantly more effective than RSV at both 48 hours (p < 0.05) and 72 hours (p < 0.05), as shown in Fig. 5.

**Fig. 5.**
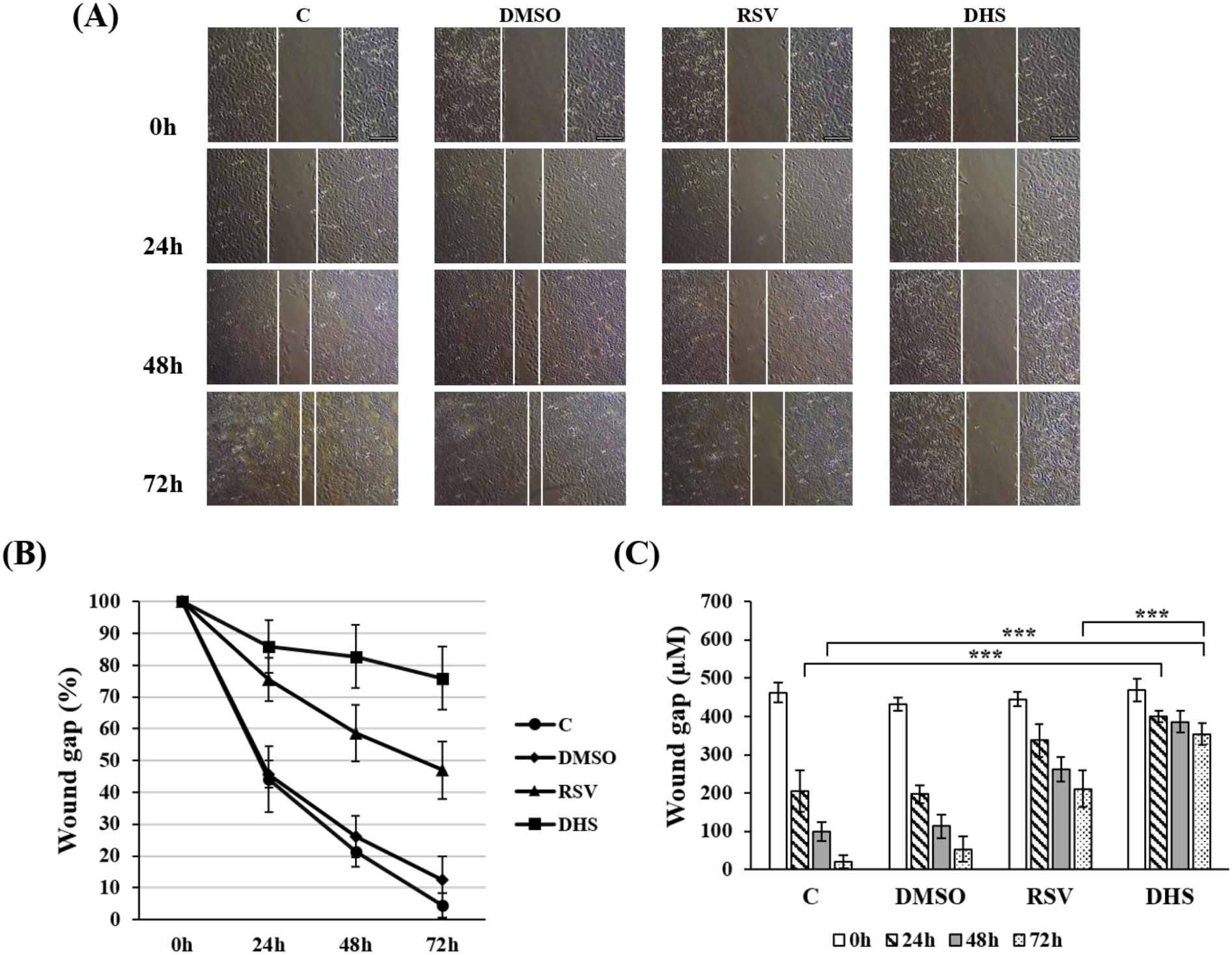
Representative images of Wound healing assay of HUH7 cells after treatment up to 72 hours with 30μM stilbenes and their solvent control (A). Percentage of the gap size over time; 100% corresponds to the wound totally open (B). Length of the wound of the four experimental conditions over time (C). *** p<0.001. Scale bar 200µm.

### 3.3 Boyden Chamber Chemotaxis Analysis

#### 3.3.1 Optimization of the Chemoattractant Concentration

The preliminary assessment measuring transwell migration across an FBS gradient (0% to 20%) demonstrated a biphasic cellular response for both cell lines (data not shown). Passive migration (0% FBS) was negligible. Migratory recruitment peaked markedly at 5% FBS. Interestingly, higher serum loads (10% and 20%) led to a progressive decline in the number of migrated cells, likely due to saturation of surface chemotactic receptors or increased viscosity. Consequently, a concentration of 5% FBS was established as the optimal chemotactic driving force for subsequent experiments.

#### 3.3.2 Suppression of Directed Chemotaxis by stilbenes

The addition of 30 μM of either stilbene to the lower compartment impaired the ability of the cells to traverse the 8 μm pores toward the 5% FBS stimulus over a 4-hour period.

In HepG2, the average number of fully migrated cells per high-power field in the vehicle control (DMSO) was 72.29 ± 25.12. This was reduced to 47.11 ± 16.26 cells/field in the presence of 30 μM RSV. In comparison, 30 μM DHS reduced the number of migrated cells to 34.25 ± 12.47 cells/field (Fig. 6).

**Fig. 6.**
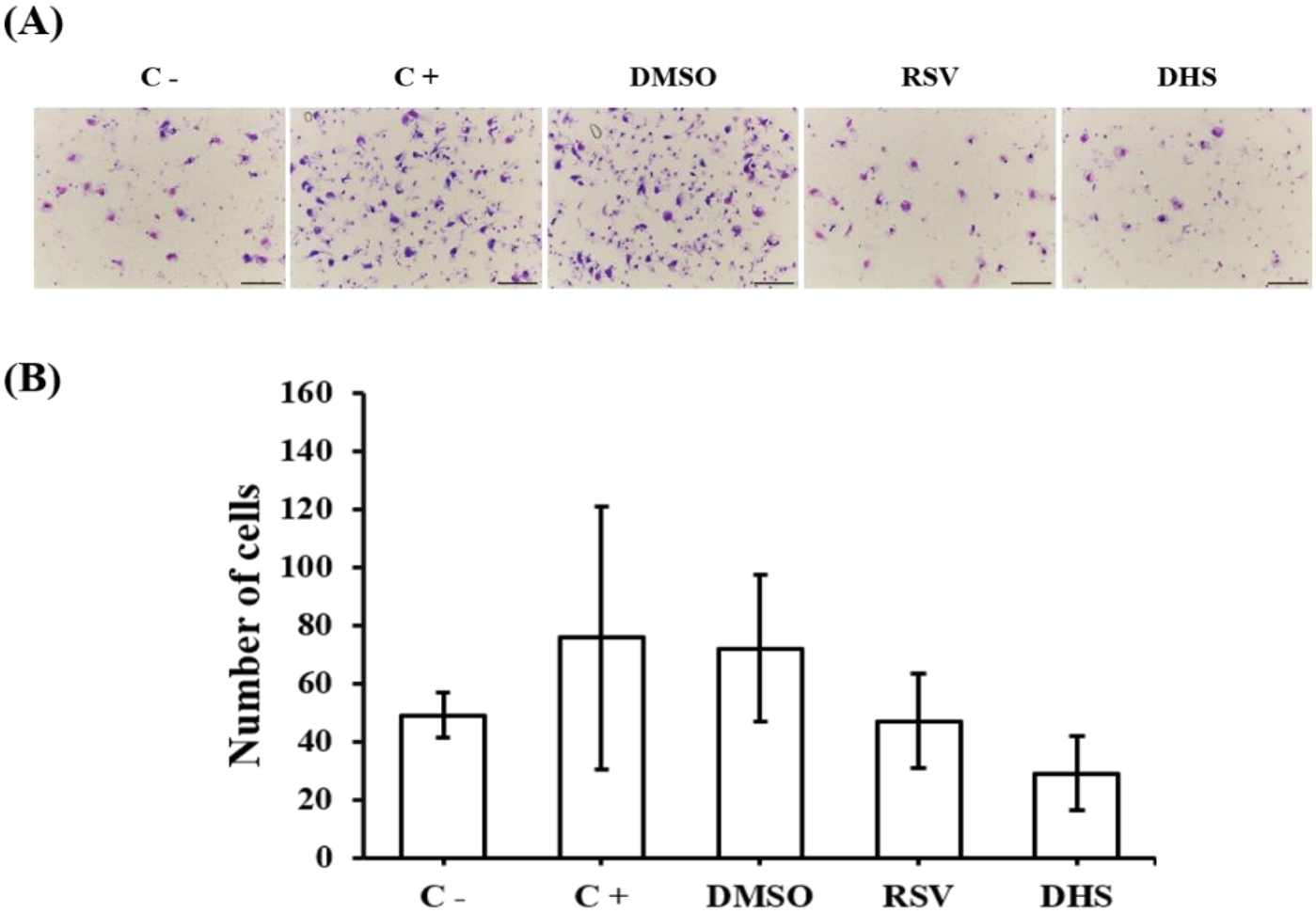
Representative images of HepG2 cells after Boyden chamber assay in the experimental conditions (A) and their relative quantification of migrated cells (B). Scale bar 100µm.

In HUH7, the DMSO vehicle control group had an average of 82.50 ± 34.18 migrated cells/field. Treatment with RSV lowered this count to 53.83 ± 26.95 cells/field, while DHS treatment resulted in a more pronounced suppression, reducing transwell migration to 27.36 ± 15.38 cells/field (Fig. 7).

**Fig. 7.**
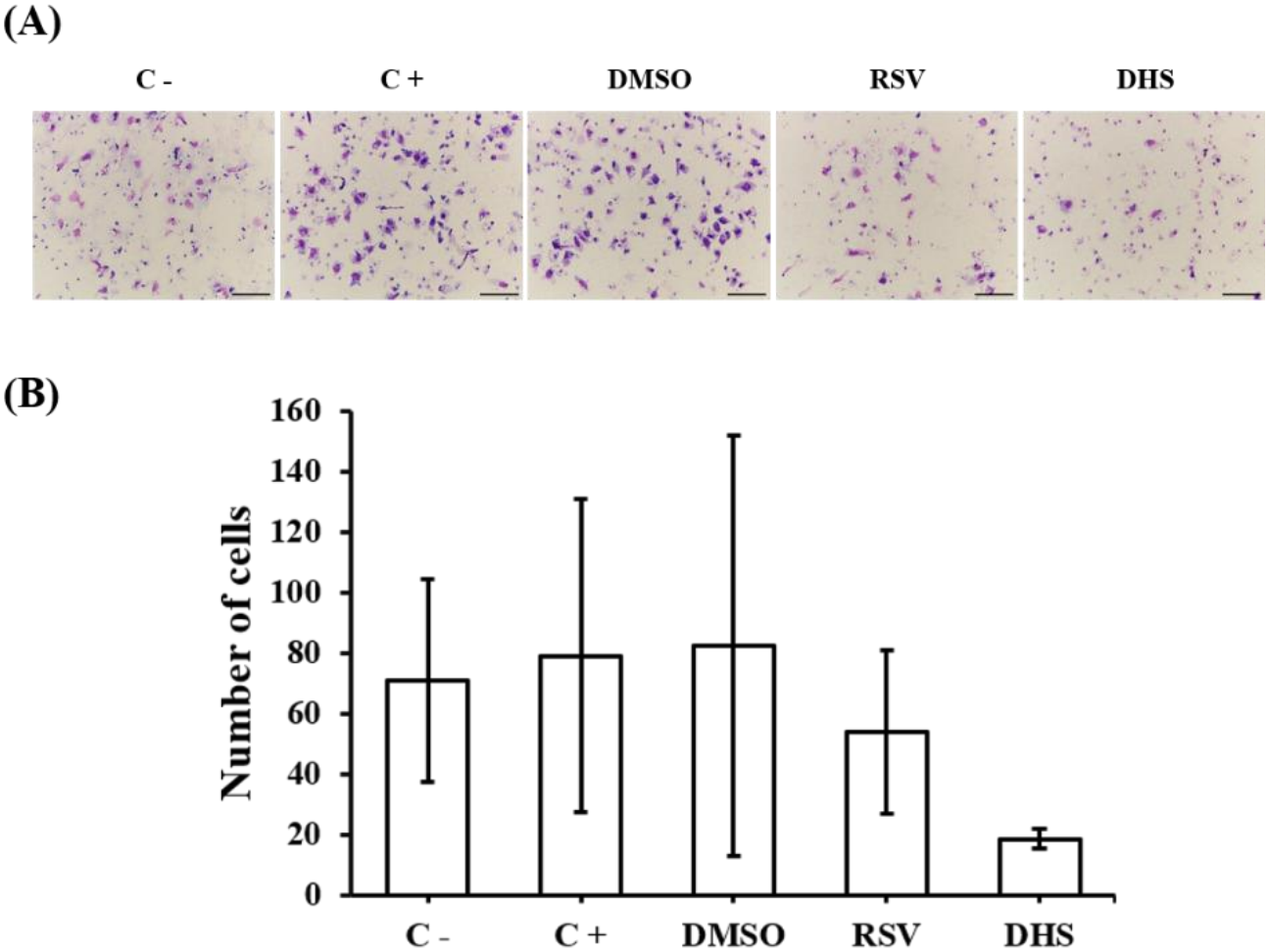
Representative images of HUH7 cells after Boyden chamber assay in the experimental conditions (A) and their relative quantification of migrated cells (B). Scale bar 100µm.

These findings indicate that DHS possesses a superior capacity to inhibit directed chemotactic invasion in both hepatocarcinoma cell models compared to parental stilbene RSV.

## 4. Discussion

The clinical application of Resveratrol (RSV) as an anticancer therapeutic is strongly limited by its unfavorable pharmacokinetic profile [8, 12]. Although RSV exhibits robust multi-targeted antitumoural properties *in vitro*, its rapid conversion by hepatic Phase II enzymes into highly polar clearance conjugates prevents it from reaching effective therapeutic thresholds *in vivo* [9]. In this study, we evaluated 4,4’-dihydroxy-trans-stilbene (DHS), a structurally symmetric analogue designed to improve upon the biological and chemical limitations of RSV. We investigated its metabolic fate and anti-migratory efficacy using two human hepatocarcinoma cell lines, HepG2 and HUH7.

Regarding their biological activity, our functional assays demonstrate that DHS possesses significantly greater anti-migratory potency than RSV. Cell migration is a key feature of the malignant phenotype, driving local tissue invasion and distant metastasis in hepatocellular carcinoma [16]. In the long-term collective migration wound healing assay, 30 μM DHS consistently achieved superior suppression of scratch closure compared to RSV. This effect was particularly pronounced in the highly motile HUH7 cell line, where DHS restricted wound closure to less than 25% over 72 hours, while control wounds closed completely. This greater efficacy was confirmed in the short-term Boyden chamber assay, where DHS more effectively suppressed directed chemotaxis toward an FBS positive control in both cell lines. The enhanced anti-migratory activity of DHS may be attributed to its unique symmetrical structure, which features hydroxyl groups at the 4 and 4’ positions [14]. This conformation may optimize spatial interactions with regulatory cytoskeletal elements, matrix metalloproteinases (MMPs), or upstream focal adhesion kinase (FAK) signaling cascades. These data agree with findings by Maccario et al. [15], demonstrating that DHS exerted in MCF7 cells a strong reduction in matrix metalloproteinase-2 and -9 activities, along with a marked inhibition of cell adhesion to extracellular matrix components, migration, and invasion.

To correlate these functional differences with pharmacokinetic properties, we utilized high-resolution mass spectrometry (UHPLC/ESI-qTOF-MS) to map the metabolic fates of both stilbenes. Our biochemical data revealed distinct, cell line-specific biotransformation pathways. In HepG2, RSV remained largely unmetabolized within the cell pellet, and in the supernatant the RSV sulphate was converted within 24 hours. This aligns with previous literature identifying sulphation as the primary metabolic clearance pathway for RSV [10].

In the same cell line, DHS altered the preferential Phase II conjugation pathway, the molecule was predominantly processed via glucuronidation within the intracellular fraction. This shift suggests that the symmetrical structure of DHS may alter its affinity for specific enzyme superfamilies, potentially decreasing its interaction with sulfotransferases (SULTs) while favoring specific UDP-glucuronosyltransferase (UGT) isoforms.

The metabolic landscape in HUH7 cells revealed a different functional mechanism. In these cells, RSV remained largely unmetabolized within the cell pellet, indicating a similar baseline expression of Phase II conjugating enzymes compared to the HepG2 model. Notably, while no DHS conjugates were detectable inside the HUH7 cell pellets, high concentrations of DHSs were recovered exclusively from the extracellular supernatant. This observation indicates the presence of a highly efficient, coupled metabolic-efflux mechanism.

Immediately upon entering the cell, DHS undergoes Phase II biotransformation, and the resulting polar conjugates are rapidly recognized and cleared probably by active ATP-binding cassette (ABC) efflux transporters, such as Multidrug Resistance-Associated Proteins (MRPs/ABCCs) [17]. Interestingly, DHSs emerged as the predominant extracellular derivative in HUH7 cultures. This suggests that while glucuronidation may occur preferentially under certain cellular conditions, the sulphate conjugate is more efficiently cleared via active efflux mechanisms.

These insights have significant implications for the translational development of stilbene-based therapeutics. Although DHS undergoes hepatic biotransformation, its higher intrinsic structural stability allows a larger fraction of the active parent compound to persist intracellularly compared to RSV, particularly in high-metabolic environments like HepG2 cells. In lower-metabolic environments like HUH7 cells, the rapid secretion of its conjugates suggests that combining DHS with selective efflux pump inhibitors (e.g., MRP2 inhibitors) could prevent extracellular clearance, thereby maximizing its intracellular retention and antitumoral efficacy.

In conclusion, this study demonstrates that 4,4’-dihydroxy-trans-stilbene exhibits superior anti-migratory activity against human hepatocarcinoma cells compared to resveratrol. This enhanced functional profile is supported by its greater metabolic stability and unique Phase II conjugation patterns. These findings highlight DHS as a promising therapeutic candidate that addresses some of the pharmacokinetic limitations of traditional stilbenes, offering a potential strategy for the treatment of advanced hepatocellular carcinoma.

## Author Contributions

Conceptualization, Monica Savio, Lucia Anna Stivala; data acquisition, Mattia De Vita, Giuseppe Gravano, Barbara Mannucci; formal analysis, investigation, Giuseppe Gravano, Mattia De Vita and Barbara Mannucci; project administration, resources, supervision, writing—original draft, Monica Savio and Lucia Anna Stivala and writing—review and editing, Monica Savio and Lucia Anna Stivala. All authors have read and approved the final version of the manuscript.

## Institutional Review Board Statement

Not applicable.

## Informed Consent Statement

Not applicable.

## Data Availability Statement

The original contributions presented in this study are included in the article/Supplementary Materials; further inquiries can be directed to the corresponding authors.

## Acknowledgements

The authors are grateful to Giulia Saraca for the technical support.

